# Glial transcriptomic clock associations with chronological age and Alzheimer’s pathology in late life

**DOI:** 10.64898/2026.12.17.774903

**Authors:** Keya Thumar, Hansruedi Mathys

## Abstract

Transcriptomic aging clocks built from single-nucleus RNA sequencing (snRNA-seq) make it possible to study aging in individual brain cell types, and their age gaps have been reported to be larger in Alzheimer’s disease (AD). How the scores of these clocks relate to chronological age and to AD pathology within late-life cohorts, where most AD brain tissue is collected, remains incompletely characterized. We applied published clocks for astrocytes, microglia, oligodendrocytes, and oligodendrocyte precursor cells (OPCs), using the published model weights without retraining, to dorsolateral prefrontal cortex snRNA-seq from two late-life cohorts, ROSMAP (358–422 donors per cell type) and SEA-AD (79–80 donors), and from an independent adult cohort (Ling et al.; 69–93 donors without schizophrenia, aged 33–93 years). Among older donors without pathologic AD, pooled correlations between clock-predicted and chronological age were close to zero (Spearman ρ 0.00 to 0.09). Across adulthood in the independent cohort, all four clocks tracked chronological age (ρ 0.63–0.70). In the 70–90-year age window that could be compared with ROSMAP, correlations were close to zero in both datasets, and the estimated change in age slope after age 70 was negative for all four clocks but not statistically significant. In the late-life cohorts, age-adjusted clock scores were associated with AD pathology, with estimates in the same direction in both cohorts (pooled: +0.64 to +1.00 years per Braak stage; +1.78 to +3.28 years with pathologic AD). After adjustment for TDP-43 and Lewy body pathology, pooled estimates retained 84–98% of their size; after excluding donors with these co-pathologies, Braak-stage associations were retained, whereas pathologic-AD estimates for astrocytes and oligodendrocytes were reduced by more than half. A small number of genes, including *FKBP5*, contributed to both the age association across adulthood and the Braak-stage association in late life. Glial clock scores were associated with AD pathology in late life, while chronological-age correlations among older donors without pathologic AD were close to zero; the extent to which aging and AD share the underlying expression changes remains open.

## Introduction

Age is the strongest risk factor for Alzheimer’s disease (AD), and the relationship between brain aging and AD remains a central question. Molecular aging clocks offer one way to study it. Trained to predict chronological age from DNA methylation^1^ or gene expression^2^, they yield an age gap, defined either as the difference between predicted and chronological age or as the residual from regressing predicted on chronological age, and age gaps are often interpreted as faster or slower biological aging; how age is accounted for in such analyses affects their interpretation^3^. In the brain, DNA methylation age of the dorsolateral prefrontal cortex is associated with AD pathology^4,5^, and methylation clocks correlate with chronological age in older donors of the same cohorts^6^, although their precision is lower in older brain tissue^7^.

Single-nucleus RNA sequencing (snRNA-seq) now makes it possible to build such clocks for individual brain cell types^8,9^. Muralidharan and colleagues trained clocks for the major cell types of the human prefrontal cortex on 31 donors aged 18–94 years, evaluated them in two independent cohorts, in which performance varied across cell types and cohorts, and applied them to the Seattle Alzheimer’s Disease Brain Cell Atlas (SEA-AD)^10^, where predicted ages of oligodendrocytes and microglia were higher in donors with high AD neuropathologic change (ADNC) than in controls^9^. Their analysis also displayed predicted age against chronological age in SEA-AD controls^9^. Chromatin-accessibility clocks applied to SEA-AD have likewise shown larger age residuals with greater AD neuropathologic change, most strongly in microglia^11^. Such differences raise the question of how a disease-associated difference in clock scores relates to biological aging.

Two properties of a clock score inform that question: how the score relates to chronological age within the population studied, and how its relation to disease compares with its relation to age in the same individuals. Brain-donation cohorts used in AD research consist largely of older donors, among whom AD pathology is common and ages span a narrow range^10,12^. A clock trained across adulthood could rank older donors by age only weakly while still capturing age-associated expression across adulthood, and an age-adjusted score can contain disease-related and technical variation even when age prediction is strong^3^. The biological interpretation of a disease-associated score difference therefore cannot be determined from that association alone, and describing age tracking and disease associations separately helps to characterize what the scores carry.

Here we applied the published astrocyte, microglia, oligodendrocyte and oligodendrocyte precursor cell (OPC) clocks, using the published model weights without retraining, to snRNA-seq of the dorsolateral prefrontal cortex from two late-life cohorts, the Religious Orders Study and Rush Memory and Aging Project (ROSMAP)^12,13^ and SEA-AD^10^, and from an independent cohort spanning adulthood^14^. We evaluated chronological-age tracking among older donors with and without pathologic AD; associations with AD pathology and cognition, alongside age in the same donors; whether these associations persisted after accounting for TDP-43 and Lewy body pathology; whether the clocks track chronological age across adulthood and within age windows of equal width; and which genes contribute to the age and pathology associations. To our knowledge, age tracking of these cell-type transcriptomic clocks within late life has not been quantified across cohorts or compared directly with their pathology associations. Analyses of SEA-AD and of the adult cohort followed written plans fixed before the clocks were applied, with deviations recorded (Supplementary Note 1).

## Results

### Applying published glial clocks to two late-life cohorts

We applied the bootstrapped-pseudobulk clocks of Muralidharan et al.^9^ for astrocytes, microglia, oligodendrocytes and OPCs to per-donor average expression profiles in ROSMAP (358–422 donors per cell type) and SEA-AD (80 donors, and three younger reference donors with glial nuclei) (Table 1; Methods). Because the clocks are linear, the prediction from a donor’s average profile equals the expected value of the original bootstrapped procedure. Applied to the clock authors’ training donors, our implementation recovered their chronological ages closely (r = 0.996–0.998; mean absolute error 1.8–2.3 years), as expected for the donors used to train the clocks; this checks that our normalization and prediction steps match the clocks’ input, not the clocks’ accuracy.

**Table 1.** Cohort characteristics.

|  | **ROSMAP** | **SEA-AD** | **Ling et al. (adult cohort)** |
|---|---|---|---|
| Brain region | Dorsolateral prefrontal cortex | Dorsolateral prefrontal cortex | Dorsolateral prefrontal cortex (BA46) |
| Donors with snRNA-seq | 427 | 85 (80 SEA-AD; 5 reference, 3 with glial nuclei) | 191 (97 unaffected; 94 with schizophrenia) |
| Donors analysed per cell type (≥ 50 nuclei) | Astrocytes 399, microglia 358, oligodendrocytes 422, OPCs 387 | Astrocytes 83, microglia 83, oligodendrocytes 83, OPCs 82 (including 3 reference donors) | Unaffected: astrocytes 92, microglia 69, oligodendrocytes 89, OPCs 93<br>All: 179, 136, 173, 180 |
| Gene reference | 10x GRCh38-3.0.0 (Ensembl 93), 33,538 genes | 38,606 genes (newer Ensembl naming) | Gene names matching Ensembl 89; 36,228 features |
| Clock weight matched by identifier | 83.6–88.9% | 95.9–98.7% | 84.1–89.6% |
| Age at death | Exact; median 87.8 years (IQR 83.7–91.9); 150 of 414 (36%) aged 90 or older | Capped at 90+; 45 of 80 donors aged 90+ | Exact; unaffected 33–93 years (median 66); schizophrenia 22–97 (median 62) |
| Pathologic AD | 238 of 427 (56%; NIA-Reagan intermediate or high likelihood) | 59 of 80 (74%; ADNC intermediate or high) | Not available |
| Braak stage V–VI | 111 of 414 (27%) | 46 of 80 (58%) | Not available |
| TDP-43 / LATE-NC stage ≥ 2 | 123 of 395 (31%) | 39 of 79 (49%) | Not available |
| Limbic or neocortical Lewy body disease | 84 of 407 (21%) | 20 of 80 (25%) | Not available |
| Cognitive measure | Annual rate of change in global cognition (421 donors) | Last CASI score before death (66 donors); dementia in 39 of 80 | Not used |
| Female | 209 of 414 (50%) | 48 of 80 (60%); reference donors 2 of 5 | Unaffected 33 of 97; schizophrenia 42 of 94 |
| Processing batches | Study and 10x chemistry as covariates | Library batches | 11 batches of about 20 donors pooled per reaction |
| Glial nuclei after quality control | Astrocytes 149,558; microglia 79,188; oligodendrocytes 645,142; OPCs 90,502 | Astrocytes 96,063; microglia 44,863; oligodendrocytes 174,976; OPCs 31,889 | Astrocytes 159,903; microglia 27,283; oligodendrocytes 102,301; OPCs 60,424 |

Denominators show donors with the variable recorded. Age, sex and Braak stage are missing for 13 ROSMAP donors, who therefore do not enter the models. ROSMAP pathologic AD follows the April 2020 RADC release; later releases revised NIA-Reagan status for up to four donors (Methods). ADNC, AD neuropathologic change; CASI, Cognitive Abilities Screening Instrument; LATE-NC, limbic-predominant age-related TDP-43 encephalopathy neuropathologic change; OPCs, oligodendrocyte precursor cells.

The clocks and the datasets use different gene annotations. The clocks use Ensembl release 98 gene names, ROSMAP was processed with Ensembl 93 (10x GRCh38-3.0.0), and SEA-AD with a newer reference (38,606 genes), in which about 30% of clock genes, mostly long non-coding RNAs with clone-based names, are named differently. We therefore matched clock genes to each dataset by Ensembl gene identifier. In SEA-AD, genes absent from the data carried 1.3– 4.1% of each clock’s weight. In ROSMAP, whose older reference lacks more of the clock genes, 83.6–88.9% of each clock’s weight was available. In the authors’ training donors, predictions using only the genes available in ROSMAP differed from full-gene predictions by 0.3–1.6 years on average (mean shift −1.6 to 0.0 years; r ≥ 0.9994), and predictions using only the genes available in SEA-AD by 0.05–0.23 years. All results below use identifier matching (Supplementary Table S2).

### Weak chronological-age associations among donors without pathologic AD

In ROSMAP donors without pathologic AD, correlations between predicted and chronological age were close to zero for all four clocks (Spearman ρ = −0.02 to 0.08; n = 157–184; Table 2; Fig. 1B). Adjusted for sex, post-mortem interval, study, sequencing chemistry and number of nuclei, predicted age changed by −0.39 to +0.27 years per 5 years of chronological age (all p ≥ 0.42). In SEA-AD, 20–21 donors lacked pathologic AD, half of them aged 90 or older; correlations were similar (ρ = 0.07–0.20), with wide confidence intervals. Pooled across cohorts (178–205 donors), ρ was 0.00 to 0.09, and every 95% confidence interval included zero (Table 2; Supplementary Table S6). Under the range-restriction assumptions described in Methods, using each clock’s correlation in the clock authors’ external validation cohort, the expected correlations over this age range were approximately 0.48 (astrocytes), 0.40 (microglia), 0.37 (oligodendrocytes) and 0.55 (OPCs), and 0.24–0.57 across a wider set of assumptions; the pooled 95% confidence intervals lay below the per-clock values for all four clocks (Fig. 1B).

**Figure 1.**
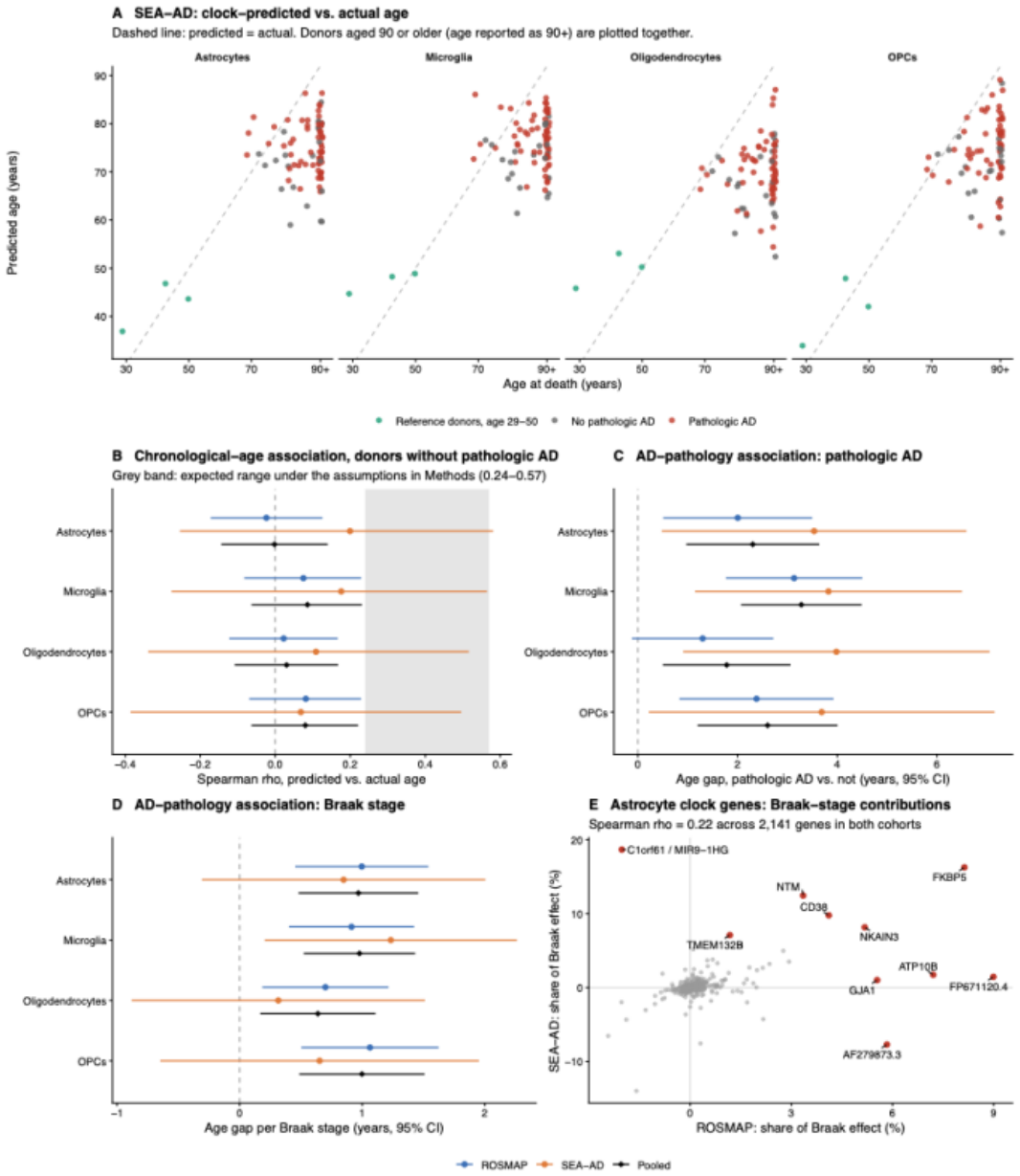
Chronological-age and AD-pathology associations of glial transcriptomic clock scores. (A) SEA-AD dorsolateral prefrontal cortex: predicted versus chronological age at death for the four glial clocks of Muralidharan et al. Ages of 90 and over are reported as 90+. The three reference donors (29–50 years) were processed in batches separate from all SEA-AD donors, so the comparison of younger and older donors is confounded with batch. (B) Spearman correlation between predicted and chronological age in donors without pathologic AD: ROSMAP (n = 157–184), SEA-AD (n = 20–21) and pooled; 95% confidence intervals and pooling use Fisher’s z. Shaded range: expected correlation under the range-restriction assumptions described in Methods across a wider set of assumptions (0.24–0.57); per-clock expected values are 0.37–0.55 (assumption-dependent). (C, D) Age-adjusted clock score (age gap) with pathologic AD and per Braak stage. Age is continuous in ROSMAP and in age groups in SEA-AD, and is included in the models with sex, post-mortem interval and number of nuclei; ROSMAP models also include study and 10x chemistry. Pathologic AD: ROSMAP, NIA-Reagan intermediate or high likelihood; SEA-AD, ADNC intermediate or high. ROSMAP n = 318–378; SEA-AD n = 79–80. Pooled estimates: fixed-effect, inverse-variance. (E) Each astrocyte clock gene’s share of the clock’s Braak-stage association (mean clock weight × the gene’s Braak slope) in ROSMAP versus SEA-AD. Genes are matched by Ensembl identifier and labelled with the clock’s gene names (Ensembl 98), followed by the current symbol where it has changed.

**Table 2.** Age tracking and AD pathology in the late-life cohorts, by cohort and pooled.

| **Cell type** | **Cohort** | **Age tracking, ρ [95% CI] (n)** | **Pathologic AD, years [95% CI]** | **Per Braak stage, years [95% CI]** |
|---|---|---|---|---|
| Astrocytes | ROSMAP | −0.02 [−0.17, 0.13] (173) | 2.00 [0.51, 3.50] | 1.00 [0.45, 1.54] |
|  | SEA-AD | 0.20 [−0.25, 0.58] (21) | 3.54 [0.48, 6.59] | 0.85 [−0.31, 2.01] |
|  | Pooled | 0.00 [−0.14, 0.14] (194) | 2.31 [0.97, 3.64]; p = 7.0 × 10<sup>−4</sup> | 0.97 [0.48, 1.46]; p = 1.0 × 10<sup>−4</sup> |
| Microglia | ROSMAP | 0.08 [−0.08, 0.23] (157) | 3.14 [1.77, 4.50] | 0.91 [0.40, 1.42] |
|  | SEA-AD | 0.18 [−0.28, 0.56] (21) | 3.82 [1.15, 6.50] | 1.23 [0.20, 2.26] |
|  | Pooled | 0.09 [−0.06, 0.23] (178) | 3.28 [2.07, 4.49]; p = 1.1 × 10<sup>−7</sup> | 0.98 [0.52, 1.43]; p = 2.5 × 10<sup>−5</sup> |
| Oligodendrocytes | ROSMAP | 0.02 [−0.12, 0.17] (184) | 1.30 [−0.12, 2.72] | 0.70 [0.19, 1.21] |
|  | SEA-AD | 0.11 [−0.34, 0.52] (21) | 3.98 [0.91, 7.05] | 0.32 [−0.88, 1.51] |
|  | Pooled | 0.03 [−0.11, 0.17] (205) | 1.78 [0.50, 3.06]; p = 0.0063 | 0.64 [0.17, 1.11]; p = 0.0078 |
| OPCs | ROSMAP | 0.08 [−0.07, 0.23] (171) | 2.38 [0.84, 3.93] | 1.06 [0.50, 1.62] |
|  | SEA-AD | 0.07 [−0.39, 0.50] (20) | 3.69 [0.22, 7.15] | 0.65 [−0.65, 1.95] |
|  | Pooled | 0.08 [−0.06, 0.22] (191) | 2.60 [1.20, 4.01]; p = 2.8 × 10<sup>−4</sup> | 1.00 [0.49, 1.51]; p = 1.3 × 10<sup>−4</sup> |

Age tracking: Spearman correlation between predicted and chronological age in donors without pathologic AD; under the range-restriction assumptions described in Methods, the expected correlations over this age range are approximately 0.48, 0.40, 0.37 and 0.55 for astrocytes, microglia, oligodendrocytes and OPCs (0.24–0.57 across a wider set of assumptions). Pathology: age-adjusted clock score (age gap), with chronological age and covariates in the model (Methods). ROSMAP n = 357, 318, 378 and 344 and SEA-AD n = 80, 80, 80 and 79 for astrocytes, microglia, oligodendrocytes and OPCs. Pooled: fixed-effect inverse-variance; estimated I^2^ was zero for seven of the eight pathology comparisons and 60% for oligodendrocyte pathologic AD.

We extended the analysis to all older donors and to donors with pathologic AD (Supplementary Table S7). Across all older donors, pooled correlations were weakly positive for microglia (ρ = 0.16, 95% CI 0.06 to 0.25), oligodendrocytes (0.10, 0.01 to 0.19) and OPCs (0.18, 0.08 to 0.27), mainly reflecting ROSMAP, and close to zero for astrocytes (0.02, −0.07 to 0.12). In donors with pathologic AD, pooled correlations were −0.01 (95% CI −0.13 to 0.12) for astrocytes, 0.10 (−0.03 to 0.23) for microglia, 0.09 (−0.03 to 0.21) for oligodendrocytes and 0.19 (0.06 to 0.31) for OPCs. Covariate-adjusted age slopes were not statistically significant in any group, and no statistically significant difference in age slope was detected between donors with and without pathologic AD (age × pathologic AD interaction, all p ≥ 0.31; Benjamini–Hochberg-adjusted p ≥ 0.72). Thus, limited chronological-age tracking was not confined to donors without pathologic AD, although three clocks showed weak positive correlations in the pooled analysis of all older donors.

### Younger reference donors in SEA-AD

SEA-AD includes neurotypical reference donors aged 29–50 years, three of whom contributed glial nuclei. In three of the four clocks, these three donors had the three lowest predicted ages among donors without pathologic AD (Fig. 1A). Mean predicted ages of older donors without pathologic AD exceeded those of the reference donors by 29.3 (astrocytes), 25.5 (microglia), 17.4 (oligodendrocytes) and 29.7 years (OPCs), against an actual difference of 45 years (exact permutation p ≤ 0.001 for each). The reference donors’ predicted ages were close to their actual ages (means 41–50 versus 40 years), whereas older donors were predicted below their actual ages, as expected for age predictors whose estimates are drawn toward the middle of the training age range. The reference donors’ libraries shared no library-preparation or sequencing batch with any SEA-AD donor, so age and processing batch cannot be separated in this comparison of three donors. We return to age across adulthood in an independent cohort below.

### Age-adjusted clock scores are associated with AD pathology in both cohorts

Higher age-adjusted clock scores (age gaps) were associated with AD pathology in both cohorts (Table 2; Fig. 1C, D). In ROSMAP, age gaps were larger in donors with pathologic AD for astrocytes (+2.00 years), microglia (+3.14) and OPCs (+2.38), with a smaller difference for oligodendrocytes that was not statistically significant (+1.30, p = 0.07), and increased with Braak stage for all four clocks (+0.70 to +1.06 years per stage). In SEA-AD, pathologic AD (ADNC intermediate or high^15^) was associated with similar or larger age gaps (+3.54 to +3.98 years; all p < 0.05), while Braak-stage estimates had wide confidence intervals (+0.32 to +1.23 years per stage; significant for microglia). The microglial associations in SEA-AD remained significant after Benjamini–Hochberg correction across the four primary tests (adjusted p = 0.023 and 0.039). In SEA-AD, permutation-based p values for these tests were similar to the model-based values (Supplementary Table S1). Leave-one-donor-out estimates for pathologic AD remained positive for every clock, although for astrocytes and OPCs removing particular donors (3 and 7 donors, respectively) raised p above 0.05. Adjustment for RNA integrity and brain pH retained 82–96% of the statistically significant estimates, with p rising just above 0.05 for the microglial Braak-stage (p = 0.065) and OPC pathologic-AD (p = 0.054) associations, and excluding one small, lower-quality library left the estimates essentially unchanged. In ROSMAP, results were similar after excluding 12 donors whose libraries showed extreme outlier expression, and the clock authors’ single-cell astrocyte clock gave associations in the same direction with somewhat smaller estimates (pathologic AD +1.43 years, p = 0.049; Braak stage +0.78 years per stage, p = 0.003) (Supplementary Table S3).

Estimates were in the same direction in both cohorts for every clock. Pooled across cohorts, age gaps increased with Braak stage (+0.64 to +1.00 years per stage) and were larger with pathologic AD (+1.78 to +3.28 years). Estimated heterogeneity (I^2^) was zero for seven of the eight pooled comparisons and 60% for the oligodendrocyte pathologic-AD estimate. Microglia had the smallest p value for the pooled pathologic-AD association and the largest estimated age-gap difference (+3.28 years, 95% CI 2.07–4.49, p = 1.1 × 10^−7^). The astrocyte, microglia and OPC associations met the Bonferroni threshold across the eight pooled pathology tests (p < 0.00625); the oligodendrocyte estimates did not (p = 0.0063 and 0.0078).

### Age and pathology in the same donors

To compare the contributions of chronological age and AD pathology to variation in predicted age, we fitted models containing both predictors, chronological age alone or pathology alone, using the same donors and covariates within each cohort (Methods). In ROSMAP, adding pathology to a model with age increased the explained variance in predicted age by 0.7–5.3 percentage points across clocks and pathology measures, whereas adding age to a model with pathology increased it by 0–0.6 points. The difference favoured pathology in all eight comparisons but was not statistically significant after Benjamini–Hochberg correction (non-nested R^2^ comparison^16^; all adjusted p ≥ 0.24). In SEA-AD, differences were small and in both directions (−0.033 to +0.066; all adjusted p = 0.81). Within these cohorts, the data therefore do not establish that pathology is more strongly associated with predicted age than chronological age is (Supplementary Table S8).

### Associations with AD pathology after accounting for TDP-43 and Lewy body pathology

Co-pathologies are common in late life: in ROSMAP, 123 of 395 donors had TDP-43 stage 2 or higher and 84 of 407 had limbic or neocortical Lewy body disease; in SEA-AD, 39 of 79 had limbic-predominant age-related TDP-43 encephalopathy neuropathologic change (LATE-NC) stage 2 or higher and 20 of 80 limbic or neocortical Lewy body disease. We addressed them in two ways in both cohorts (Methods). First, after adjustment for TDP-43/LATE-NC stage^17^ and limbic or neocortical Lewy body disease, pooled estimates retained 84–98% of their unadjusted size, with all pooled p ≤ 0.0083 (Table 4; Fig. 2). Within cohorts, 10 of 13 interpretable tests retained at least half of their estimate with p < 0.05; the other three retained 72–90% of their estimates, with confidence intervals that included zero. No association met the pre-set criterion for substantial reduction after adjustment (less than half of the estimate retained, with a confidence interval including zero). Additional adjustment for vascular pathology gave similar results, and the co-pathologies themselves showed no consistent association with age gaps (Supplementary Table S4).

**Figure 2.**
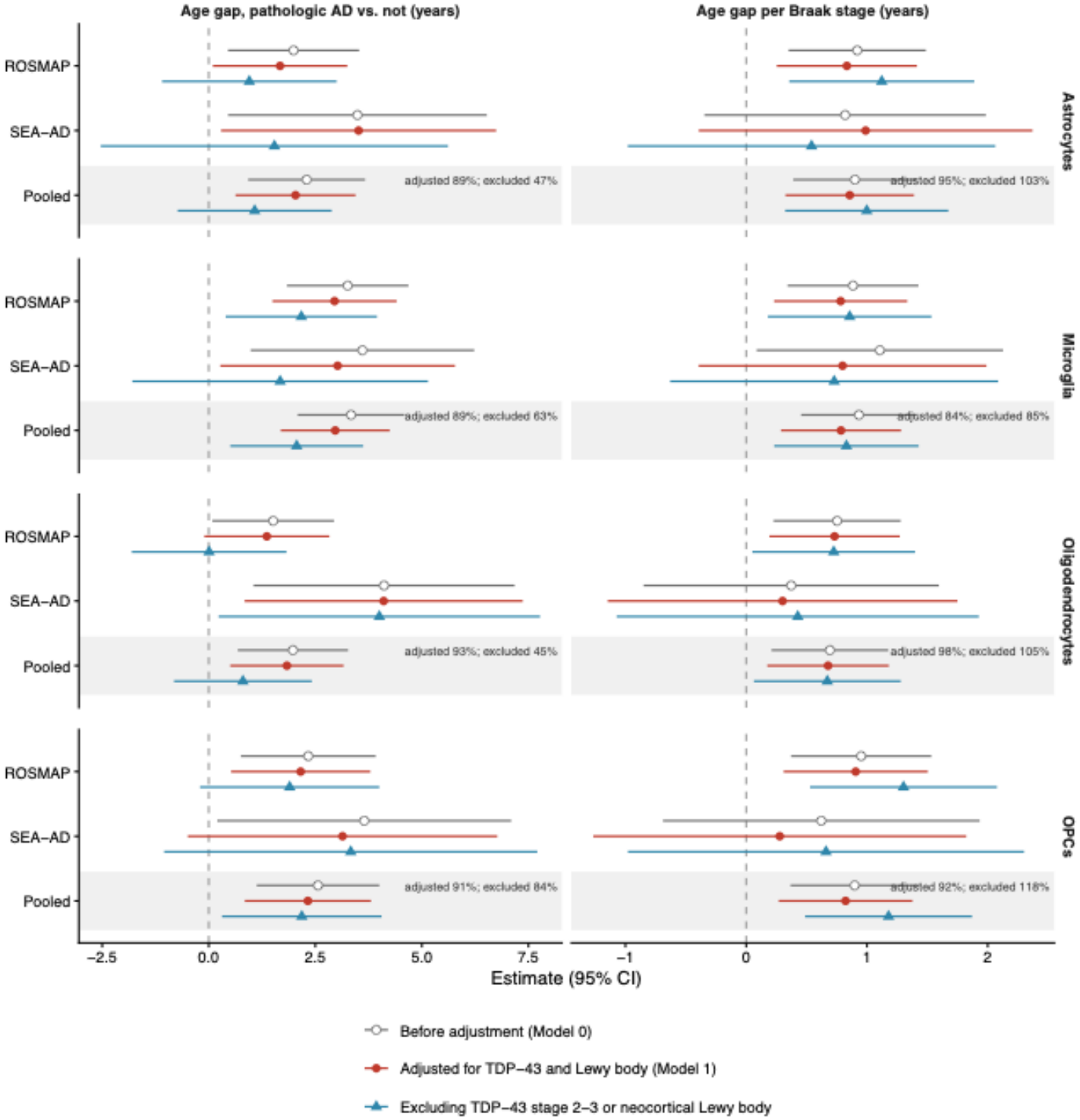
AD-pathology associations before and after adjustment for, and exclusion of, TDP-43 and Lewy body pathology. Age-gap estimates (95% CI) for pathologic AD versus not (left) and per Braak stage (right) for each clock in ROSMAP, SEA-AD and both cohorts pooled (fixed-effect, inverse-variance). Open grey circles: before adjustment (Model 0, the main model refitted on the donors with co-pathology data; ROSMAP n = 292–343, SEA-AD n = 78–79). Filled red circles: after adjustment for TDP-43/LATE-NC stage and limbic or neocortical Lewy body disease (Model 1). Blue triangles: after excluding donors with neocortical Lewy body disease or TDP-43/LATE-NC stage 2–3 (ROSMAP, 156 of 426 donors removed; SEA-AD, 41 of 80). Labels on the pooled rows give the percentage retained after adjustment (Model 1 relative to Model 0; 84–98%) and after exclusion (relative to the main pooled estimate; 45–84% for pathologic AD and 85–118% per Braak stage; Table 4).

Second, we excluded donors with neocortical Lewy body disease or TDP-43/LATE-NC stage 2– 3, which removed 156 of 426 ROSMAP donors and 41 of 80 SEA-AD donors. In the restricted sample, pooled Braak-stage associations retained 85–118% of the main estimates (Table 4).

Pooled pathologic-AD estimates retained 63% (microglia) and 84% (OPCs) of the main estimates, and 47% (astrocytes; 1.08 years, 95% CI −0.73 to 2.88) and 45% (oligodendrocytes; 0.80, −0.81 to 2.42). For astrocytes, the reduction was similar in both cohorts (47% retained in ROSMAP and 44% in SEA-AD); for oligodendrocytes it reflected ROSMAP, where the estimate, not statistically significant before exclusion, fell to 0.01 years, whereas the SEA-AD estimate was unchanged (4.00 years, p = 0.038). In SEA-AD, the microglial estimate was also reduced (44% retained). Also excluding ROSMAP donors with missing TDP-43 or Lewy body information gave similar estimates (Supplementary Table S9). Braak-stage associations were thus retained under both approaches, whereas the pathologic-AD estimates for astrocytes and oligodendrocytes were smaller and less precise in the restricted sample, which also differs from the full cohorts in size and case mix.

### The clock authors’ SEA-AD comparison

Muralidharan et al. reported higher age acceleration of oligodendrocytes and microglia in SEA-AD donors with high ADNC than in controls^9^. Our pipeline differs in cell-type annotation and in modelling age in groups. We therefore repeated their comparison to assess whether the reported findings were also supported under our analysis approach. Comparing high ADNC with not AD or low ADNC, and adjusting for age, sex, post-mortem interval and brain pH, we obtained a positive microglial age-gap difference (+4.39 years, 95% CI 1.39–7.38, p = 0.0049), which was robust to removing any single donor and to restricting controls to donors without AD (+4.85 years, p = 0.029) (Table 3). Astrocytes showed a similar difference (+3.60 years, p = 0.035) and OPCs a difference of similar size (+3.86 years, p = 0.052). Thus, our reanalysis supported the original microglial finding, whereas the oligodendrocyte estimate was in the same direction but did not reach statistical significance (+2.48 years, p = 0.17).

**Table 3.**
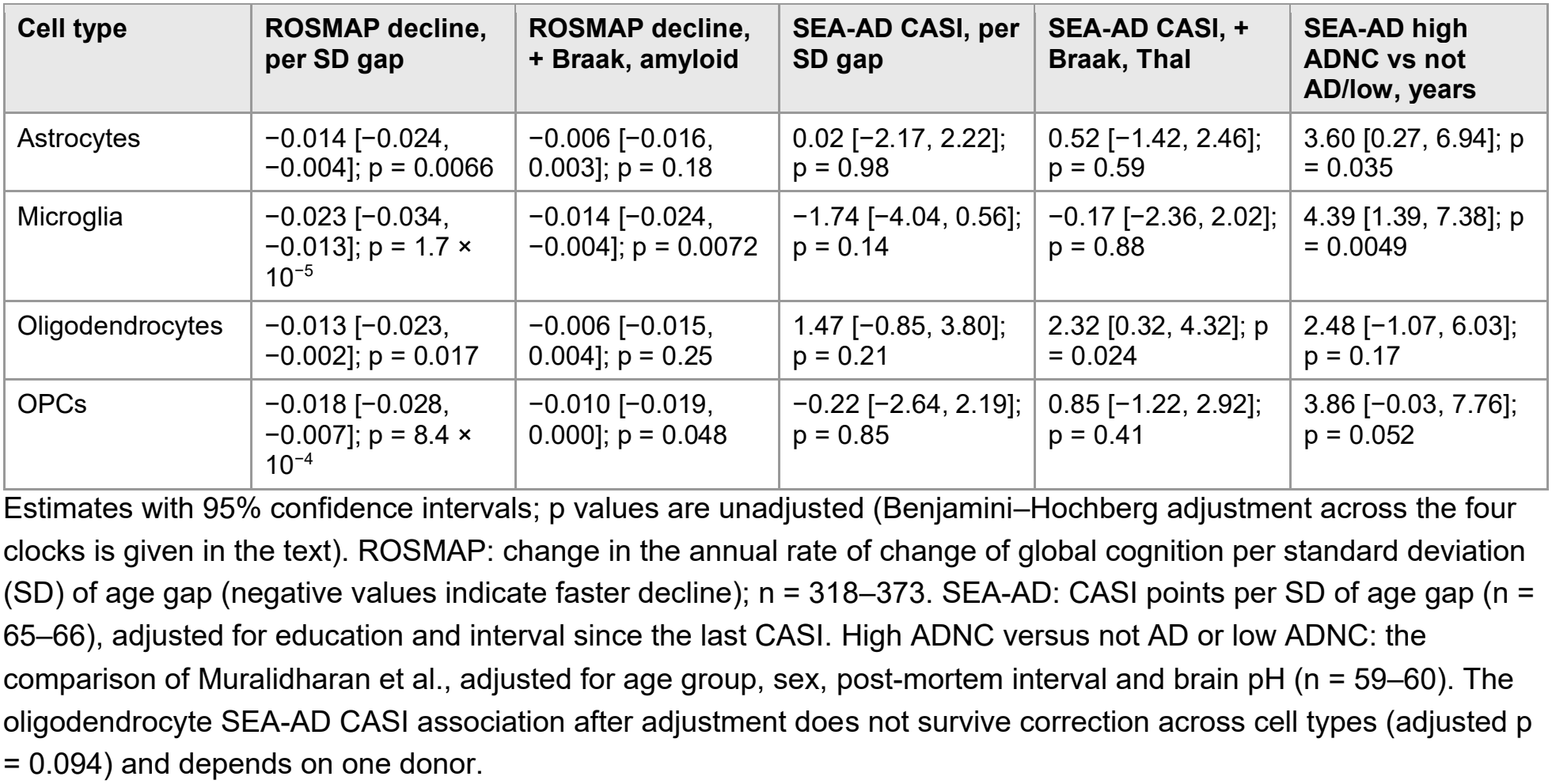
Cognition and the clock authors’ SEA-AD comparison.

| **Cell type** | **ROSMAP decline, per SD gap** | **ROSMAP decline, + Braak, amyloid** | **SEA-AD CASI, per SD gap** | **SEA-AD CASI, + Braak, Thal** | **SEA-AD high ADNC vs not AD/low, years** |
|---|---|---|---|---|---|
| Astrocytes | −0.014 [−0.024, −0.004]; p = 0.0066 | −0.006 [−0.016, 0.003]; p = 0.18 | 0.02 [−2.17, 2.22]; p = 0.98 | 0.52 [−1.42, 2.46]; p = 0.59 | 3.60 [0.27, 6.94]; p = 0.035 |
| Microglia | −0.023 [−0.034, −0.013]; p = 1.7 × 10<sup>−5</sup> | −0.014 [−0.024, −0.004]; p = 0.0072 | −1.74 [−4.04, 0.56]; p = 0.14 | −0.17 [−2.36, 2.02]; p = 0.88 | 4.39 [1.39, 7.38]; p = 0.0049 |
| Oligodendrocytes | −0.013 [−0.023, −0.002]; p = 0.017 | −0.006 [−0.015, 0.004]; p = 0.25 | 1.47 [−0.85, 3.80]; p = 0.21 | 2.32 [0.32, 4.32]; p = 0.024 | 2.48 [−1.07, 6.03]; p = 0.17 |
| OPCs | −0.018 [−0.028, −0.007]; p = 8.4 × 10<sup>−4</sup> | −0.010 [−0.019, 0.000]; p = 0.048 | −0.22 [−2.64, 2.19]; p = 0.85 | 0.85 [−1.22, 2.92]; p = 0.41 | 3.86 [−0.03, 7.76]; p = 0.052 |

Estimates with 95% confidence intervals; p values are unadjusted (Benjamini–Hochberg adjustment across the four clocks is given in the text). ROSMAP: change in the annual rate of change of global cognition per standard deviation (SD) of age gap (negative values indicate faster decline); n = 318–373. SEA-AD: CASI points per SD of age gap (n = 65–66), adjusted for education and interval since the last CASI. High ADNC versus not AD or low ADNC: the comparison of Muralidharan et al., adjusted for age group, sex, post-mortem interval and brain pH (n = 59–60). The oligodendrocyte SEA-AD CASI association after adjustment does not survive correction across cell types (adjusted p = 0.094) and depends on one donor.

**Table 4.** Pooled AD-pathology associations before and after adjustment for, and exclusion of, TDP-43 and Lewy body pathology.

| **Measure** | **Cell type** | **Main pooled estimate [95% CI]** | **Adjusted (Model 0 → Model 1); % retained** | **After exclusion [95% CI]; % of main** |
|---|---|---|---|---|
| Pathologic AD, years | Astrocytes | 2.31 [0.97, 3.64] | 2.30 → 2.04, p = 0.005; 89% | 1.08 [−0.73, 2.88]; 47% |
|  | Microglia | 3.28 [2.07, 4.49] | 3.34 → 2.97, p = 5 × 10<sup>−6</sup>; 89% | 2.06 [0.50, 3.62]; 63% |
|  | Oligodendrocytes | 1.78 [0.50, 3.06] | 1.97 → 1.83, p = 0.007; 93% | 0.80 [−0.81, 2.42]; 45% |
|  | OPCs | 2.60 [1.20, 4.01] | 2.56 → 2.33, p = 0.002; 91% | 2.18 [0.31, 4.05]; 84% |
| Per Braak stage, years | Astrocytes | 0.97 [0.48, 1.46] | 0.90 → 0.86, p = 0.002; 95% | 1.00 [0.32, 1.67]; 103% |
|  | Microglia | 0.98 [0.52, 1.43] | 0.93 → 0.79, p = 0.002; 84% | 0.83 [0.23, 1.43]; 85% |
|  | Oligodendrocytes | 0.64 [0.17, 1.11] | 0.69 → 0.68, p = 0.008; 98% | 0.67 [0.06, 1.28]; 105% |
|  | OPCs | 1.00 [0.49, 1.51] | 0.90 → 0.82, p = 0.004; 92% | 1.18 [0.49, 1.87]; 118% |

Main: pooled estimates from Table 2. Adjusted: Model 0 (main model refitted on donors with co-pathology data) and Model 1 (adding TDP-43/LATE-NC stage and limbic or neocortical Lewy body disease), pooled; p for Model 1; % retained = Model 1 / Model 0. Exclusion: donors with neocortical Lewy body disease or TDP-43/LATE-NC stage 2–3 removed (ROSMAP 156 of 426; SEA-AD 41 of 80), pooled; % of the main pooled estimate. Cohort-specific estimates and sample sizes are in Supplementary Tables S4 and S9.

### Age gaps and cognition

In ROSMAP, larger age gaps were associated with faster decline in global cognition for all four clocks (−0.013 to −0.023 change in the annual rate of change per standard deviation of age gap; unadjusted p ≤ 0.017, Benjamini–Hochberg-adjusted p < 0.05 across the four clocks; Table 3). After adjustment for Braak stage and amyloid burden, the association remained for microglia (−0.014, 95% CI −0.024 to −0.004; unadjusted p = 0.0072, adjusted p = 0.029) and was nominal for OPCs (−0.010, 95% CI −0.019 to 0.000; unadjusted p = 0.048, adjusted p = 0.096), with no statistically significant association for astrocytes or oligodendrocytes. SEA-AD has no public longitudinal measure of decline. With the last Cognitive Abilities Screening Instrument (CASI) score before death as outcome (n = 65–66), the microglial association was negative before adjustment for pathology (−1.74 points per SD, 95% CI −4.04 to 0.56; p = 0.14) and attenuated toward zero after adjustment for Braak stage and Thal phase (−0.17, 95% CI −2.36 to 2.02; p = 0.88). A positive oligodendrocyte association after adjustment for pathology (+2.32 points, 95% CI 0.32 to 4.32; unadjusted p = 0.024, adjusted p = 0.094) depended on a single donor and is not interpreted. The ROSMAP findings therefore link higher glial clock age gaps to both greater AD pathology and faster cognitive decline.

### Age tracking across adulthood in an independent cohort

To ask whether the weak age associations within late life are specific to that age range, we applied the clocks to snRNA-seq of dorsolateral prefrontal cortex from an independent cohort of 191 donors aged 22–97 years, 94 of them with schizophrenia (Ling et al.^14^; Table 1). Primary analyses used the donors without schizophrenia (69–93 donors per cell type; ages 33–93 years, SD 12.5–12.7). Clock genes were matched by Ensembl identifier and covered 84–90% of each clock’s weight. In the clock authors’ training donors, predictions using only these genes correlated with full-gene predictions at r = 0.9995–0.9998, with mean absolute differences of 1.3–1.4 years for astrocytes, microglia and OPCs and a downward shift of 5.5 years for oligodendrocytes (Methods).

Across adulthood, all four clocks tracked chronological age (Spearman ρ = 0.63–0.70; all Benjamini–Hochberg-adjusted p < 10^−5^; Table 5; Fig. 3A), similar to the values expected for this age spread from the clocks’ external validation (0.73, 0.63, 0.60 and 0.79 for astrocytes, microglia, oligodendrocytes and OPCs; Methods). Predicted ages were compressed relative to chronological age (0.39–0.58 years of predicted age per year of age) and lower on average (mean error −3.7 to −7.4 years; mean absolute error 8.5–9.7 years). Results were similar in donors with schizophrenia (ρ = 0.57–0.63), with no statistically significant difference in age slope by diagnosis (age × diagnosis, all p ≥ 0.40), and changed little when any single batch or donor was left out (largest change in ρ, 0.04; Supplementary Table S11).

**Figure 3.**
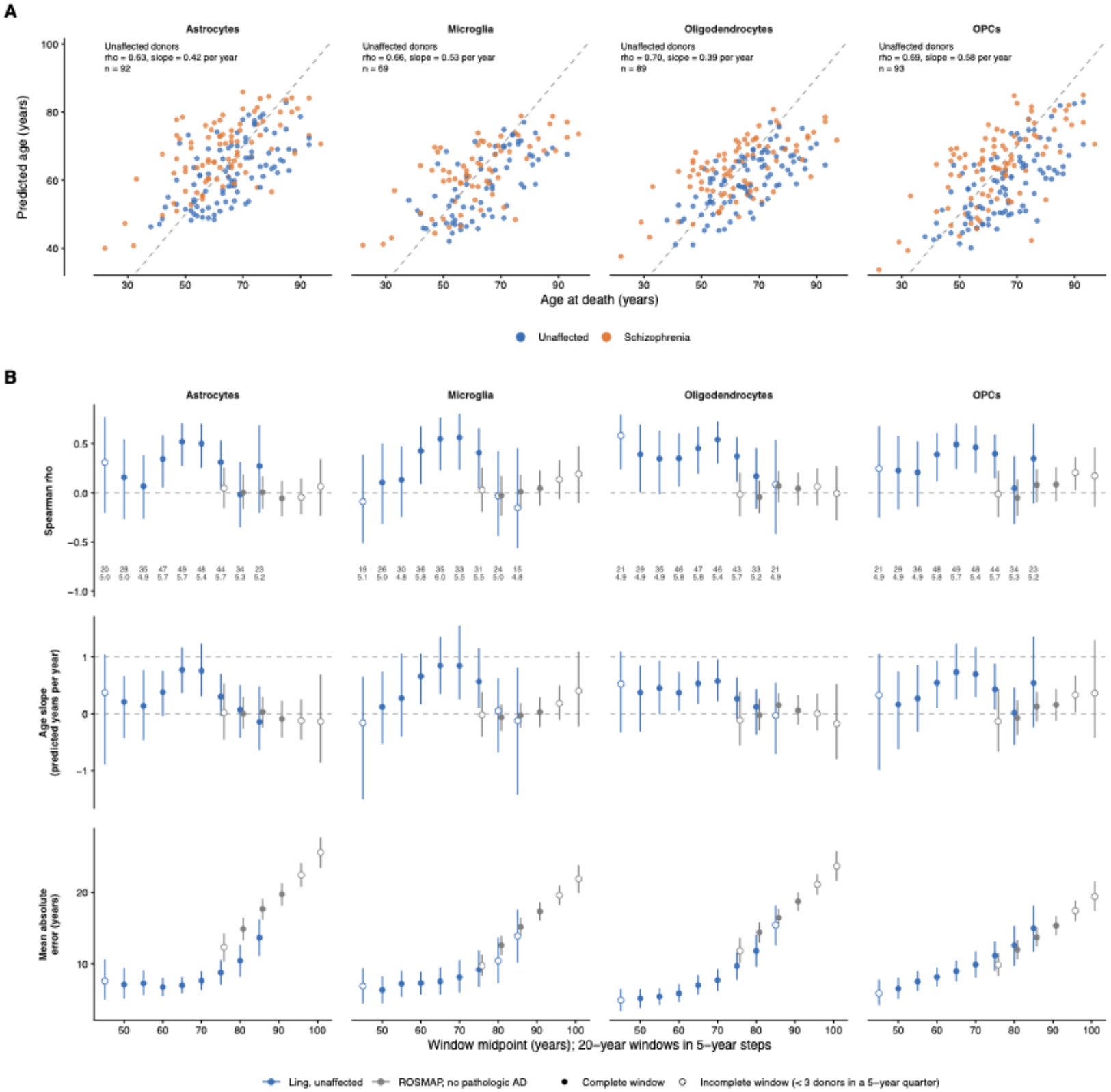
Age tracking across adulthood in an independent cohort. Dorsolateral prefrontal cortex snRNA-seq of Ling et al. (A) Predicted versus chronological age at death for the four glial clocks; donors without schizophrenia (blue) and with schizophrenia (orange), each with at least 50 nuclei of the cell type. Dashed line: predicted = chronological age. Statistics refer to donors without schizophrenia (Spearman ρ; age slope adjusted for sex, post-mortem interval, number of nuclei and batch). (B) Spearman ρ, age slope (years of predicted age per year of age) and mean absolute error in 20-year windows advanced in 5-year steps, plotted at the window midpoint, for donors without schizophrenia (blue) and ROSMAP donors without pathologic AD (grey). Bars, 95% intervals from 2,000 donor bootstrap resamples; overlapping windows are not independent. Numbers below the ρ points give the number of Ling donors in each window and their age standard deviation (years). Open circles mark windows with fewer than 3 donors in any 5-year quarter. Dashed lines mark slopes of 0 and 1 predicted years per chronological year.

**Table 5.** Age tracking across adulthood in the adult cohort (Ling et al.).

| **Clock** | **n** | **ρ [95% CI]** | **Age slope, years per year [95% CI]** | **MAE; mean error (years)** | **Change in slope after 70 [95% bootstrap CI]** | **Schizophrenia: n; ρ [95% CI]** | **Age × diagnosis [95% CI]; p** |
|---|---|---|---|---|---|---|---|
| Astrocytes | 92 | 0.63 [0.48, 0.74] | 0.42 [0.25, 0.59] | 8.8; −3.7 | −0.20 [−0.69, 0.31] | 87; 0.57 [0.40, 0.69] | −0.003 [−0.180, 0.174]; 0.97 |
| Microglia | 69 | 0.66 [0.50, 0.78] | 0.53 [0.30, 0.76] | 8.7; −5.2 | −0.33 [−1.00, 0.50] | 67; 0.63 [0.46, 0.76] | −0.074 [−0.279, 0.131]; 0.47 |
| Oligodendrocytes | 89 | 0.70 [0.58, 0.80] | 0.39 [0.25, 0.53] | 8.5; −5.8 | −0.14 [−0.52, 0.33] | 84; 0.60 [0.44, 0.72] | −0.062 [−0.207, 0.084]; 0.40 |
| OPCs | 93 | 0.69 [0.56, 0.78] | 0.58 [0.41, 0.74] | 9.7; −7.4 | −0.14 [−0.75, 0.46] | 87; 0.62 [0.47, 0.73] | −0.070 [−0.254, 0.113]; 0.45 |

Unaffected donors unless stated. ρ, Spearman correlation between predicted and chronological age (all Benjamini–Hochberg-adjusted p < 10<sup>−5</sup>). Age slope: predicted age regressed on age, sex, post-mortem interval, log number of nuclei and batch. A slope of 1 corresponds to one additional year of predicted age per year of chronological age. MAE, mean absolute error; mean error, predicted minus actual age (missing clock genes may contribute to the oligodendrocyte prediction error, as they lowered predictions by an average of 5.5 years in the training-donor check). Change in slope after 70: second coefficient of the pre-specified two-segment model (all Benjamini–Hochberg-adjusted p = 0.65). Age × diagnosis: difference in age slope between donors with and without schizophrenia in the combined cohort.

In 20-year windows advanced in 5-year steps, correlations were highest in the windows covering ages of about 55–80 years (ρ = 0.45–0.56) and close to zero in the 70–90-year window (ρ = −0.02 to 0.17 for the three clocks with complete coverage of this window; Fig. 3B). Windows below about 50 years had incomplete age coverage, because only two donors were younger than 40. Batch explained 22–29% of the variance in age among these donors, above our pre-set threshold, so window estimates were also computed with batch in the model; the patterns described held with batch included. The pre-specified two-segment model estimated a change in age slope after age 70 of −0.14 to −0.33 predicted years per year across the four clocks, which was not statistically significant (Benjamini–Hochberg-adjusted p = 0.65); the 95% bootstrap intervals ranged from −0.52 to −1.00 at their lower ends to +0.31 to +0.50 at their upper ends (Table 5). In the 70–90-year window, which had complete age coverage in both Ling and ROSMAP for astrocytes, oligodendrocytes and OPCs, correlations were close to zero in both datasets (Ling −0.02 to 0.17; ROSMAP −0.05 to 0.00; Fig. 3B). In the 75–95-year window, also complete in both datasets for astrocytes and OPCs, Ling correlations were higher (0.27 and 0.35), with wide intervals that included zero, whereas ROSMAP correlations remained close to zero (0.01 and 0.08); no window was complete in both datasets for microglia. Thus, the clocks, as implemented here, captured broad adult age differences in an independent cohort.

The weak chronological-age associations in the late-life cohorts therefore do not imply a general failure of this implementation to detect age-associated expression.

### Genes contributing to the pathology and age associations

Because predicted age is linear in gene expression, each clock’s association with Braak stage decomposes exactly into per-gene contributions (Methods). For the astrocyte clock, the signal was concentrated in both cohorts: 9 of 2,158 clock genes accounted for half of the net estimated Braak-stage coefficient in ROSMAP, and 4 of 2,375 in SEA-AD (Fig. 4B). *FKBP5* was the second-largest contributor in both cohorts (8.1% in ROSMAP, 16.3% in SEA-AD), and five genes (*FKBP5*, *NTM*, *CD38*, *NKAIN3* and *MSI2*) were among the ten largest contributors in both (Fig. 1E; Fig. 4A; Supplementary Table S5). Across the 2,141 clock genes measured in both cohorts, contributions were positively correlated (Spearman ρ = 0.22), and ROSMAP’s ten leading genes carried 52% of the SEA-AD signal. Agreement was partial: the largest contributor in ROSMAP, a long non-coding RNA (*FP671120.4*; ENSG00000278996; 9.0%), contributed 1.5% in SEA-AD, and the largest in SEA-AD, *MIR9-1HG* (*C1orf61*; 18.7%), contributed slightly in the opposite direction in ROSMAP (−2.0%). Removing the clock genes that tracked a reactive-astrocyte score (71 in ROSMAP, 76 in SEA-AD) left 99% and 92% of the Braak effect, respectively.

**Figure 4.**
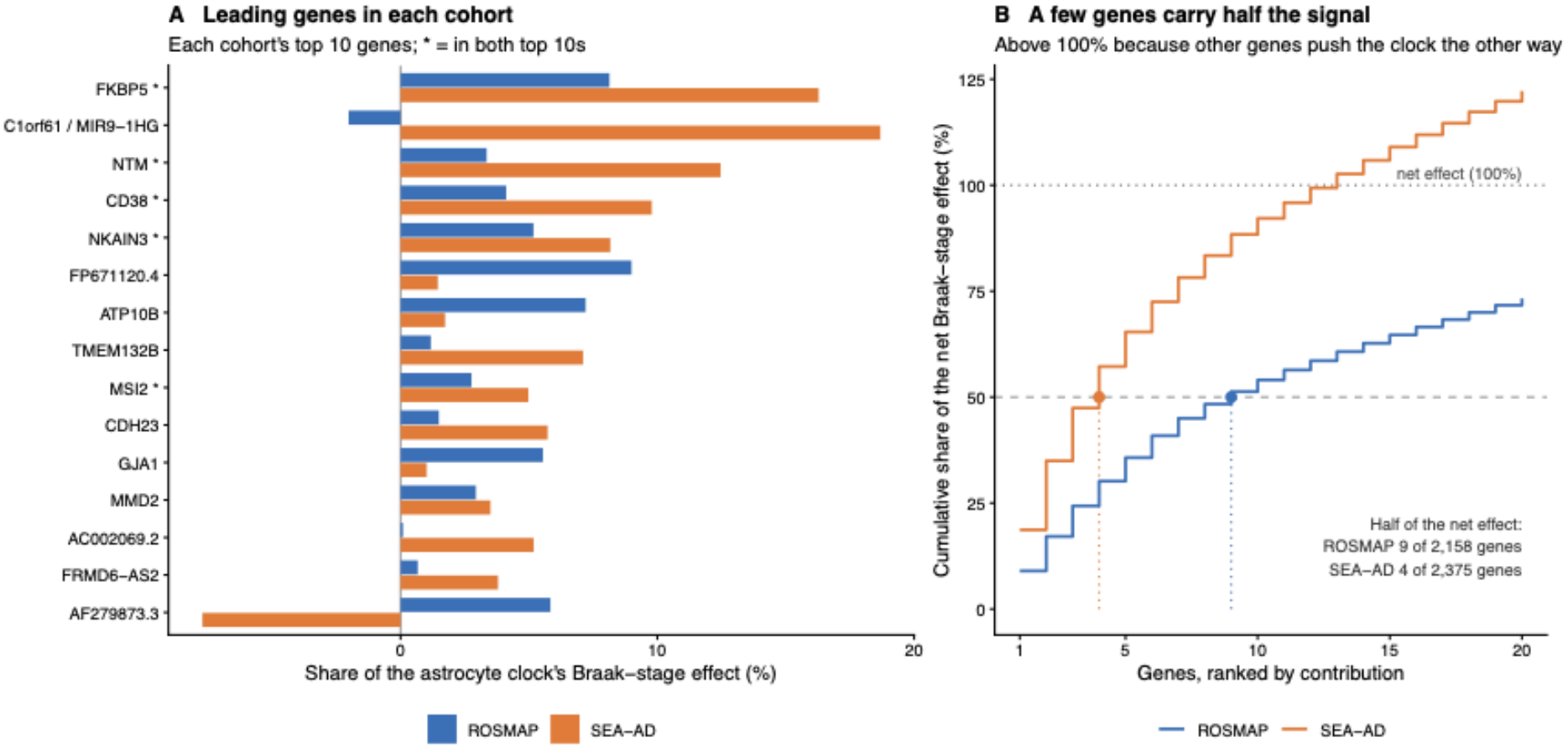
Genes contributing to the astrocyte clock’s Braak-stage association in two cohorts. (A) Contribution of each gene to the astrocyte clock’s Braak-stage association (mean clock weight × the gene’s Braak-stage slope, as a percentage of the net estimated coefficient) for the union of each cohort’s ten largest contributors. Asterisks mark genes among the ten largest in both cohorts. Genes are matched across cohorts by Ensembl identifier and named as in the clock (Ensembl 98), with the current symbol after a slash where it has changed. (B) Cumulative contribution of the 20 leading genes, ranked by contribution. Half of the net estimated coefficient is reached with 9 of 2,158 genes in ROSMAP and 4 of 2,375 in SEA-AD; cumulative values exceed 100% because other genes shift the clock in the opposite direction.

We next decomposed the age slope across adulthood in Ling in the same way, for all four clocks, and compared it with the Braak-stage decomposition in each late-life cohort (Supplementary Fig. S2; Supplementary Table S12). The leading genes overlapped: 4–8 of the ten leading contributors to the Ling age slope were also among the ten leading contributors to the Braak-stage association for astrocytes, microglia and oligodendrocytes, and 2–6 for OPCs. *FKBP5* was the largest contributor to the Ling age slope for astrocytes (7.9%) and the second largest for oligodendrocytes (8.2%), and first or second for the Braak-stage association in both cohorts for these cell types; for microglia, *SLC1A3*, *FGL1*, *FOXP1* and *ZBTB16* were among the leading genes in all three comparisons. Across all clock genes, agreement was weaker (ρ = −0.06 to 0.25). Because both decompositions are weighted by the same clock weights, some overlap among leading genes is expected even without shared biology, so in an exploratory analysis we also compared each gene’s own associations without weights. Partial correlations with age in Ling and with Braak stage agreed weakly across each clock’s genes (ρ = −0.03 to 0.26), significantly by permutation in two of eight comparisons (microglia with SEA-AD, OPCs with ROSMAP), neither of which was seen in the other cohort. *FKBP5* expression increased with age across adulthood (partial r = 0.34 in astrocytes and 0.28 in oligodendrocytes) and with

Braak stage (r = 0.12–0.23 across the two cohorts). These findings identify specific genes, most consistently *FKBP5*, that contribute to both the age association across adulthood and the Braak-stage association in late life. However, they provide limited evidence for a broader correspondence between the age-associated and Braak-associated expression patterns across the full set of clock genes.

## Discussion

In two late-life cohorts, correlations between glial clock-predicted and chronological age were close to zero among donors without pathologic AD and weakly positive for three clocks across all older donors, while age-adjusted clock scores were associated with AD pathology, with estimates in the same direction in both cohorts. The pathology associations persisted after adjustment for measured TDP-43 and Lewy body pathology; after exclusion of donors with these co-pathologies, Braak-stage associations were retained and pathologic-AD estimates for astrocytes and oligodendrocytes were smaller. In an independent cohort spanning adulthood, all four clocks tracked chronological age, with correlations similar to those expected for that age spread, and in the 70–90-year window, correlations were close to zero in both datasets.

The adult cohort helps to interpret the late-life results. The clocks captured age-associated expression across adulthood in data generated and processed independently of their training, so the weak correlations in ROSMAP and SEA-AD do not reflect a general difficulty in applying the clocks to other datasets. Several explanations for weak correlations within late life are compatible with our data and are not mutually exclusive. The age range among older donors is narrow, which attenuates any correlation, although the observed late-life correlations were below the assumption-dependent expectation calculated for that range. Another possible explanation is that some age-associated expression changes develop across adulthood and then level off in late life. A clock capturing these changes could distinguish younger from older adults while poorly distinguishing chronological ages among older donors. In addition, the clocks were trained on only 31 donors spanning adulthood, so their weights may capture late-life change less precisely than change across the full adult range. Brain-donation cohorts of older donors are also selected for survival, and technical differences between datasets could contribute. DNA methylation clocks correlate more strongly with chronological age among older ROSMAP donors^6^, so the precision of age prediction within late life may differ between molecular layers and training designs.

The higher age-adjusted clock scores associated with AD pathology indicate that the clocks assign older ages to these expression profiles than expected for donors of the same chronological age. The Ling results establish that the same models capture chronological-age differences across adulthood. Together, these findings show that expression differences associated with adult age and with AD pathology can both influence the scores. However, a clock combines many genes into a single prediction, and different combinations of expression changes can produce a higher predicted age.

Our gene analyses begin to address the extent to which the expression changes associated with age across adulthood overlap with those associated with AD pathology in late life. Several leading genes contributed to both the adult-age and Braak-stage associations, most consistently *FKBP5*, although correspondence across all clock genes was weak, with or without the clock weights. These findings identify specific overlapping contributions but provide limited evidence for a broadly shared expression pattern. Where the same genes show associations in the same direction, several explanations could account for their relationships with both adult age and AD pathology. Age-associated changes could increase susceptibility to AD, AD could amplify those changes, or both processes could occur. Similarities could also reflect biological influences shared by the two settings or distinct mechanisms affecting the same genes. Sampling variation and the common clock weights may also contribute to apparent overlap. The gene comparisons do not establish the biological mechanisms or causal relationships underlying this overlap.

Whether higher scores should be interpreted as greater biological age depends on what that term is intended to mean. If biological age is defined operationally by the clock, the AD-associated differences represent older biological ages according to that measure. Age-associated and disease-associated expression changes are not mutually exclusive categories. For example, if AD-related expression changes were more common among older training donors, the model could have learned those changes as features of older age. Those changes would then be both age-associated and disease-associated. Whether such disease-related changes should be included in the concept of biological aging is a matter of definition. Our analyses characterize the associations of the clock scores with age and AD pathology but do not determine where that definitional boundary should be drawn. The empirical conclusion is that AD pathology is associated with higher values of these age-trained molecular scores.

Whether the higher age-adjusted clock scores associated with AD pathology indicate more advanced biological aging depends on how biological aging is defined.

In the main pooled analysis, the estimated age-gap difference associated with pathologic AD was largest for microglia, whose transcriptional responses to amyloid and tau pathology are extensive^13,18^. In astrocytes and oligodendrocytes, *FKBP5* was a leading contributor to both the age and the Braak-stage associations. *FKBP5* encodes FKBP51, a glucocorticoid-responsive co-chaperone whose brain expression rises with age and which promotes tau aggregation and neurotoxicity in experimental models^19,20^. Its consistent contribution makes it a candidate link between age-associated gene expression and tau pathology in glia, which remains to be tested directly.

Within the late-life cohorts, we could not establish that pathology explains more variation in predicted age than chronological age does when both are evaluated in the same donors. The co-pathology analyses gave complementary results: adjustment retained most of each association, and the Braak-stage associations were also retained after exclusion, whereas exclusion reduced the pooled pathologic-AD estimates for astrocytes and oligodendrocytes. Exclusion removed about a third of ROSMAP donors and half of SEA-AD donors and changes the case mix, and adjustment assumes additive effects, so neither approach excludes a contribution of co-pathology or a stronger AD association in donors who also have co-pathology.

In ROSMAP, the microglial age gap was associated with faster cognitive decline after adjustment for Braak stage and amyloid burden, suggesting that it may capture aspects of microglial state relevant to cognition beyond these measures, although measurement error in pathology and other confounding cannot be excluded. The association was not supported for the last CASI score in the smaller SEA-AD sample, which used a different cognitive outcome; longitudinal data will be needed.

Our study has limitations. ROSMAP and SEA-AD are cross-sectional at death, so age gaps cannot be followed over time. SEA-AD is small, ages of 90 and over are capped, and its comparison with three younger reference donors is confounded with processing batch. The adult cohort has no AD neuropathology data, its gene annotation covers 84–90% of each clock’s weight, with a downward shift in oligodendrocyte predictions in the training-donor check, batch was associated with age, and few donors were younger than 40 or older than 85. Cell types were annotated by the original studies in ROSMAP and the adult cohort and by our marker-based procedure in SEA-AD, and pathologic AD was defined differently in the two late-life cohorts. Our pipeline differs from the clock authors’ in cell-type annotation and in modelling age in groups in SEA-AD, and in their SEA-AD comparison our oligodendrocyte estimate, although in the same direction, did not reach statistical significance. The same-donor comparison of age and pathology was adapted for SEA-AD after the ROSMAP results had been seen (Methods). Finally, we examined four glial clocks from one study; neuronal clocks and clocks built by other methods remain to be evaluated in the same way.

Glial transcriptomic clock scores were associated with AD pathology in two late-life cohorts, while pooled correlations with chronological age among older donors without pathologic AD were close to zero. In an independent cohort, the same clocks tracked chronological age across adulthood. These observations are compatible with several relationships between aging and disease, and do not by themselves establish how much biological aging has occurred or how rapidly it has proceeded. Reporting age tracking within the population studied alongside disease associations in the same donors can help in interpreting clock scores in late-life brain tissue.

## Methods

### Ethics

This study analysed de-identified data. ROSMAP was approved by an Institutional Review Board of Rush University Medical Center, and all participants signed an informed consent, an Anatomic Gift Act and a repository consent allowing their data to be shared. SEA-AD donors were enrolled through the Adult Changes in Thought study and the University of Washington Alzheimer’s Disease Research Center under protocols approved by their institutional review boards. The Ling et al. data are open access through NeMO.

### Cohorts and data

#### ROSMAP

ROSMAP are longitudinal clinical-pathologic cohort studies of aging and dementia in which participants agree to annual clinical evaluation and brain donation^12^. We used snRNA-seq of dorsolateral prefrontal cortex from 427 donors, generated at the Massachusetts Institute of Technology^13^, processed with Cell Ranger and the 10x GRCh38-3.0.0 reference (Ensembl 93), with the cell-type annotations of the original study. Clinical and neuropathological variables were obtained from the Rush Alzheimer’s Disease Center (RADC): pathologic AD (NIA-Reagan criteria, intermediate or high likelihood^12^), Braak stage, amyloid burden, TDP-43 stage, Lewy body disease, cerebral amyloid angiopathy, arteriolosclerosis, microinfarcts, education, post-mortem interval, sex, study, sequencing chemistry and the person-specific rate of change in global cognition^21^. Pathologic AD status matched the April 2020 RADC release for all 427 donors (238 with pathologic AD). Later releases revised the NIA-Reagan classification for one donor (releases from February 2023 to November 2024; 239 with pathologic AD) and for four donors in the January 2026 release (236 with pathologic AD); our analyses use the 2020 classification. Braak stage and CERAD score matched the 2023–2024 releases. Lewy body disease and microinfarcts were taken from RADC dataset 652 (2020 release), the first available RADC file covering at least 95% of donors (96%). Exact ages at death were used in the ROSMAP analyses.

#### SEA-AD

SEA-AD donors came from the community-based Adult Changes in Thought study and the University of Washington Alzheimer’s Disease Research Center^10^. We used snRNA-seq libraries of dorsolateral prefrontal cortex generated by the Allen Institute for Brain Science for SEA-AD (183 libraries from 85 donors, including five neurotypical reference donors) as Cell Ranger filtered feature-barcode matrices (38,606 genes), with individual, biospecimen, assay and file-manifest metadata from the AD Knowledge Portal (syn26223298; syn28256462). Every library matched exactly one donor through the file manifest. ADNC, Braak stage, Thal phase, CERAD score, LATE-NC stage, Lewy body disease, cerebral amyloid angiopathy, arteriolosclerosis, microinfarcts, cognitive status, CASI score and interval from last CASI, education, post-mortem interval, brain pH and sex were taken from the individual metadata, and RNA integrity from the assay metadata. Ages of 90 and over are reported as 90+.

#### Adult cohort (Ling et al.)

We used open-access processed data from Ling et al.^14^ (NeMO archive; dorsolateral prefrontal cortex, BA46): the authors’ per-reaction count matrices for each cell type, which contain nuclei selected after ambient-RNA correction and confidently assigned to a single donor from transcribed SNPs; per-nucleus metadata (donor, cell class, mitochondrial fraction); and donor metadata (age, sex, post-mortem interval, schizophrenia status and batch). The 191 donors were processed in 11 batches of about 20 donors pooled per reaction; each reaction’s processing date reproduced the donor table’s batch assignment for every donor and was used as batch.

### Quality control, cell types and donor profiles

#### SEA-AD

Each library was processed separately. Nuclei with 1,200–100,000 UMIs, 800–12,000 detected genes and less than 5% mitochondrial reads were retained, matching the thresholds used to build the clocks^9^, and doublets were removed with scDblFinder^22^. Counts were normalized to 10,000 per nucleus and log-transformed (log1p). Within each library, nuclei were clustered with Seurat^23^ (2,000 variable genes, 30 principal components, 20 for the neighbor graph, Louvain resolution 1.0), and clusters were named from the mean normalized expression of canonical marker sets: astrocytes (*AQP4*, *SLC1A2*, *ALDH1L1*, *FGFR3*, *SLC4A4*), microglia (*P2RY12*, *CSF1R*, *CX3CR1*, *DOCK8*, *APBB1IP*), oligodendrocytes (*MOBP*, *PLP1*, *ST18*, *MOG*, *OPALIN*), OPCs (*PDGFRA*, *VCAN*, *CSPG4*, *PCDH15*), neurons (*SNAP25*, *RBFOX3*, *SYT1*, *SLC17A7*, *GAD1*, *GAD2*) and vascular cells (*CLDN5*, *FLT1*, *PDGFRB*, *DCN*). A cluster was labelled with a glial or vascular type if that set’s score was at least 0.5, at least twice that of every other glial or vascular set, and at least 1.5 times that of the neuronal set. Clusters in which the neuronal set scored highest were labelled neurons, and all others were excluded as ambiguous. Of 1,740,988 nuclei, 1,568,346 passed quality control and 166,757 doublets were removed, leaving 96,063 astrocytes, 44,863 microglia, 174,976 oligodendrocytes and 31,889 OPCs (Supplementary Fig. S1).

#### Adult cohort

Nuclei were joined to the metadata by reaction and barcode (all nuclei matched, and every nucleus’s cell class agreed with its file). We applied the same thresholds (UMIs and genes counted in the matrix; mitochondrial fraction below 0.05 from the metadata) and used the authors’ cell classes, taking polydendrocytes as OPCs. Gene lists differed between reactions; a gene absent from a reaction’s file was counted as zero for that reaction’s nuclei, and such genes were rarely detected where present (median 0.000–0.003% of nuclei, against 0.34–1.08% for genes present in every file). After quality control, 159,903 astrocytes, 27,283 microglia, 102,301 oligodendrocytes and 60,424 OPCs remained.

#### Donor profiles

For each donor and cell type, log-normalized expression (log1p of counts per 10,000) was averaged over all nuclei of that type across the donor’s libraries or reactions. Donors with at least 50 nuclei of a cell type were analysed for that type. ROSMAP profiles were computed in the same way from the original annotations (astrocytes; microglia, comprising Mic P2RY12, Mic TPT1 and Mic MKI67; oligodendrocytes; OPCs).

### Aging clocks and gene matching

We used the bootstrapped-pseudobulk clocks of Muralidharan et al. for astrocytes, microglia, oligodendrocytes and OPCs (Supplementary Data 5n, 5o, 5m and 5p; Zenodo 10.5281/zenodo.15188642), with the published model weights and without retraining, and their single-cell astrocyte clock (5b) as a sensitivity analysis in ROSMAP^9^. Predicted age was the mean of the five fold-specific models. Because the clocks are linear, the prediction from a donor’s average profile equals the expected prediction from the original procedure of averaging predictions over bootstrapped samples of nuclei.

Clock gene names matched Ensembl release 98 for 99.9% of genes. We converted them to Ensembl gene identifiers and matched them to each dataset by identifier: for SEA-AD, using the identifiers in the Cell Ranger feature files; for ROSMAP, by rebuilding the GRCh38-3.0.0 gene list from the Ensembl 93 annotation using the gene types retained by 10x Genomics, which reproduced all 33,538 genes and 99.93% of ROSMAP gene names; for the adult cohort, whose feature names matched Ensembl release 89 (99.96% of names outside merged multi-gene features), by converting names with exactly one Ensembl 89 identifier and leaving merged features unmatched. Clock genes absent from a dataset contributed zero. Before testing, we required that genes absent from SEA-AD carry no more than 2% of a clock’s weight. Where more weight was missing (oligodendrocytes in SEA-AD, 4.1%; all four clocks in the adult cohort, 10.4–15.9%), we required that predictions in the authors’ 25–28 training donors per cell type with all clock genes and with only the matched genes be highly correlated (r ≥ 0.95 in the adult-cohort plan). In these training donors, our pipeline with all clock genes recovered chronological age with r = 0.996–0.998 and a mean absolute error of 1.8–2.3 years (a check of the pipeline, since these donors trained the clocks). Predictions with only the matched genes differed from full-gene predictions by a mean of 0.05–0.23 years for SEA-AD genes (r ≥ 0.9999), 0.29–1.61 years for ROSMAP genes (r ≥ 0.9994; mean shifts −1.61 to −0.04 years) and 1.26–1.41 years for adult-cohort genes, except for oligodendrocytes, whose predictions shifted down by 5.54 years (r = 0.9995–0.9998; mean shifts +0.99, −1.27, −5.54 and +1.23 years for astrocytes, microglia, oligodendrocytes and OPCs) (Supplementary Table S2).

### Age-adjusted clock scores and covariates

The age gap (age-adjusted clock score) was the residual of predicted age after regression on chronological age: continuous age in ROSMAP and the adult cohort, and age group (under 80, 80–84, 85–89, 90 and over) in SEA-AD, where ages of 90 and over are capped. Chronological age, entered in the same way, was also included as a covariate in every pathology, cognition, co-pathology and gene-contribution model, which makes these models equivalent to modelling predicted age directly with age as a covariate^3^. Models also included sex, post-mortem interval and log number of nuclei, plus study and sequencing chemistry in ROSMAP. Cognitive models also included education and, in SEA-AD, the interval between the last CASI and death.

### Pre-specified analyses

ROSMAP analyses followed plans fixed in the analysis code before the clocks were applied. SEA-AD and adult-cohort analyses followed written plans fixed after donor profiles were built and before any clock was applied to those data. Additional analyses were specified before they were run, and changes to the original analysis plan are documented with dates and reasons in Supplementary Note 1. Age tracking: the Spearman correlation between predicted and chronological age among donors without pathologic AD (in SEA-AD, ages of 90 and over ranked as tied), and in ROSMAP the change in predicted age per 5 years of age. Lifespan contrast (SEA-AD): mean predicted age of donors without pathologic AD minus that of the reference donors, with an exact permutation p value over all assignments of three donors.

Pathology: age gap regressed on pathologic AD (ROSMAP: NIA-Reagan intermediate or high likelihood; SEA-AD: ADNC intermediate or high^15^) and, separately, on Braak stage. Cognition: in ROSMAP, the rate of decline in global cognition regressed on the standardized age gap, without and with adjustment for Braak stage and amyloid burden; in SEA-AD, the last CASI score regressed on the standardized age gap, without and with adjustment for Braak stage and Thal phase. The clock authors’ comparison: SEA-AD age gap in ADNC high versus not AD or low donors, adjusted for age group, sex, post-mortem interval and brain pH; adding Braak stage to this comparison was not informative (wide confidence intervals), because nearly all high-ADNC donors are at Braak stages V–VI. Multiple testing was controlled with the Benjamini–Hochberg procedure^24^ across the four primary tests within each cell type, and across the four clocks for cognition; p values in tables are unadjusted.

### Age tracking by group and age versus pathology in the same donors

In each late-life cohort, age tracking was also estimated in all older donors with known pathologic AD status and in donors with pathologic AD: the Spearman correlation and the covariate-adjusted age slope (ROSMAP, per 5 years; SEA-AD, per age band), and, in all donors, an age × pathologic AD interaction (Benjamini–Hochberg across clocks). To compare age and pathology in the same donors, we fitted predicted age on (i) age, pathology and covariates, (ii) age and covariates and (iii) pathology and covariates, on one set of donors complete for all variables, separately for Braak stage and pathologic AD. The additional contribution of pathology was R^2^(i) − R^2^(ii) and that of age R^2^(i) − R^2^(iii); their difference equals R^2^(iii) − R^2^(ii). The pre-specified test used r2redux::r2_diff^16^ to compare covariate-adjusted predicted age regressed on pathology with that regressed on age. Because this function accepts at most two predictor columns per model, it could not be applied with SEA-AD’s three age-group columns; for both cohorts we therefore also compared the fitted values of models (iii) and (ii), which tests R^2^(iii) − R^2^(ii) directly. This addition was made after the ROSMAP results of the pre-specified test had been seen; both tests are reported for ROSMAP, and the reading rule was unchanged. Benjamini–Hochberg correction was applied across the eight tests within each cohort.

### Expected age correlations within the late-life age range

To place observed age correlations in context, we estimated the correlation expected over the age range of our donors for a clock with the accuracy reported in the authors’ external validation, using the correction for direct range restriction. If a clock’s predictions correlate with age at r_v_ in a validation cohort with age standard deviation SD_v_, and the relationship between predicted and chronological age is linear, with the same slope and residual standard deviation in the validation and target samples, the ratio of the residual standard deviation to the absolute age slope is k = SD_v_ × √(1/r_v_^2^ − 1), and the expected correlation in a sample with age standard deviation SD_t_ is r_t_ = 1/√(1 + (k/SD_t_)^2^). The clock authors evaluated their bootstrapped cell-type clocks in an external snRNA-seq cohort (Fröhlich et al.^25^; 33 donors aged 32–82 years, age standard deviation 12.55 years) and provided the predictions (Supplementary Data 11m–p of ref. 9). Averaging each donor’s predictions over bootstrap samples and cross-validation folds, as in our pipeline, the validation correlations were r_v_ = 0.72 (astrocytes), 0.63 (microglia), 0.60 (oligodendrocytes) and 0.78 (OPCs); the paper reports 0.56–0.78 across all of its bootstrapped cell-type clocks, and small differences reflect the level at which predictions are averaged. SD_t_ was the standard deviation of age among ROSMAP donors without pathologic AD, whose ages are exact (6.6–6.7 years across the four clocks); SEA-AD ages are capped at 90 and were not used for this calculation. With SD_v_ = 12.55 years, the expected correlations were 0.48, 0.40, 0.37 and 0.55, respectively. Because the validation correlations come from 33 donors and these assumptions may not hold, we also evaluated the lowest and highest correlations reported across cell types (0.56 and 0.78) with SD_v_ = 12, 15 and 18 years, which gave approximately 0.24–0.57 (Supplementary Table S10). For the adult cohort, the per-clock calculation with the age standard deviation of unaffected donors (12.5–12.7 years) gave 0.73, 0.63, 0.60 and 0.79. The calculated range is an approximate benchmark rather than a criterion for clock validity: the validation correlations are estimates from finite samples whose uncertainty was not propagated, and the assumptions of a linear relationship with the same slope and residual standard deviation may not hold. It also estimates a Pearson correlation using numerical ages, whereas we report Spearman correlations based on age ranks. In SEA-AD, all donors aged 90 or older have the same recorded age, so the analysis cannot distinguish a 91-year-old from a 97-year-old.

### Pooling across cohorts

Cohort-specific estimates were combined by fixed-effect inverse-variance meta-analysis; correlations were pooled on Fisher’s z scale. Heterogeneity was summarized with I^2^.

### Co-pathology adjustment and exclusion

Model 0 was the main pathology model, refitted on the donors with co-pathology data. Model 1 added TDP-43 or LATE-NC stage (0–3)^17^ and limbic or neocortical Lewy body disease (yes or no; in ROSMAP, dlbdx ≥ 2). Model 2 further added cerebral amyloid angiopathy, arteriolosclerosis and any microinfarct. Models 0 and 1 were pooled across cohorts. Rules fixed before running were applied where Model 0 had p < 0.05: an association was described as retained if Model 1 kept at least 50% of the Model 0 estimate with p < 0.05, as substantially reduced after adjustment if it kept less than 50% and its 95% confidence interval included zero, and as partly attenuated otherwise. For the exclusion analysis, donors with neocortical Lewy body disease or TDP-43/LATE-NC stage 2–3 were removed in both cohorts. Some ROSMAP donors had missing information about TDP-43 or Lewy body pathology, so we could not determine whether they met the exclusion criteria. These donors were retained in the initial analysis. We then repeated the analysis after also excluding donors with missing pathology information, to check whether their inclusion affected the findings. After these exclusions, we estimated the associations between AD pathology and age-adjusted clock scores separately in ROSMAP and SEA-AD. We combined the cohort-specific estimates using inverse-variance weighting. We then divided the pooled estimate after exclusion by the pooled estimate before exclusion and multiplied by 100 to calculate the percentage retained.

### Age windows across adulthood (adult cohort)

Primary analyses used unaffected donors. Across the full range we estimated Spearman and Pearson correlations (95% CI by Fisher’s z), the age slope from predicted age regressed on age, sex, post-mortem interval, log number of nuclei and batch (years of predicted age per year of age), and the mean absolute and mean signed error, with Benjamini–Hochberg correction across the four clocks. A clock was described as tracking age across adulthood if the correlation and slope were both positive with adjusted p < 0.05. We then used 20-year windows advanced in 5-year steps ([30, 50) to [75, 95)), reporting donor counts and age spread, the correlation, the age slope (covariates sex, post-mortem interval and log number of nuclei) and the mean absolute error; estimates were shown for windows with at least 10 donors. A window was considered complete in a dataset if each of its four 5-year quarters contained at least 3 donors, and only windows complete in both datasets were compared with ROSMAP donors without pathologic AD, using the same covariates. Because batch was associated with age (more than 10% of age variance explained), each window slope was also estimated with batch added (batches with fewer than two donors in a window pooled), and window patterns were interpreted only if they held with and without batch. Uncertainty was estimated from 2,000 bootstrap resamples of donors, recomputing every window in each resample; overlapping windows were not treated as independent. A single pre-specified test of weakening used a continuous two-segment model, predicted age ∼ age + max(age − 70, 0) + full-range covariates, in which the second coefficient is the change in slope after 70, the lower end of the ROSMAP and SEA-AD age ranges (youngest donors 70.3 and 68.0 years), with a donor-bootstrap 95% interval and p value and Benjamini–Hochberg correction across clocks. Analyses were repeated in donors with schizophrenia and in the combined cohort with diagnosis and an age × diagnosis term.

Sensitivity analyses left out one batch or one donor at a time. A planned sensitivity analysis excluding the original authors’ outlier donors was dropped because their donor labels could not be matched to the open-access donor identifiers, and the single-cell astrocyte clock was not applied in this cohort (Supplementary Note 1).

### Gene contributions

Each clock’s association with Braak stage was decomposed exactly into per-gene contributions: each gene’s mean clock weight multiplied by the coefficient of Braak stage in a regression of that gene’s expression on Braak stage and the covariates of the pathology model. Contributions sum to the clock’s Braak coefficient. To ask whether the astrocyte signal reflects reactivity, we recomputed it after removing clock genes correlating at r ≥ 0.5 with a reactive score, the mean z-score of *GFAP*, *VIM*, *CD44*, *SERPINA3*, *CHI3L1* and *OSMR*. The age slope across adulthood in the adult cohort was decomposed in the same way, with the full-range covariates. Genes were matched across cohorts by Ensembl identifier and compared by the Spearman correlation of contributions and the overlap of the ten leading contributors. In an exploratory analysis, we compared each gene’s associations without applying clock weights: partial correlations with age (adult cohort) and with Braak stage (ROSMAP and SEA-AD), each with the covariates above, compared across each clock’s genes by Spearman correlation. Significance was assessed with 2,000 permutations of age residualized on the covariates, which keeps the correlation structure among genes, with Benjamini–Hochberg correction across the eight comparisons.

### Sensitivity analyses

In SEA-AD, Freedman–Lane permutation p values^26^ (5,000 permutations) were computed for the pathology and CASI tests, and leave-one-donor-out estimates for every statistically significant association. The SEA-AD pathology and CASI tests were also repeated with adjustment for RNA integrity and brain pH, and after excluding one small library with elevated ambient oligodendrocyte signal. In ROSMAP, the age-tracking, pathology and cognition analyses were repeated after excluding 12 donors whose libraries showed extreme outlier expression, and, for astrocytes, with the clock authors’ single-cell astrocyte clock, which was applied in ROSMAP only.

### Computational verification and software

Reported values were checked by recomputing them with separately written code from per-library data, donor metadata and clock files; the verification script is provided with the analysis code. Analyses used R 4.4.0 with Bioconductor 3.19 and the packages Seurat 5.5.1, SeuratObject 5.4.0, scDblFinder 1.18.0, AnnotationHub 3.12.0, ensembldb 2.28.1, hdf5r 1.3.15, data.table 1.18.6.1, r2redux 1.0.18, readxl 1.5.0.1, ggplot2 4.0.3, ggrepel 0.9.8 and patchwork 1.3.2.

## Data availability

ROSMAP single-nucleus RNA-seq data from Mathys et al.^13^ are available through the AD Knowledge Portal (Synapse syn52293417; https://doi.org/10.7303/9618323), and ROSMAP clinical and neuropathological data (https://doi.org/10.7303/9618239) can be requested from the Rush Alzheimer’s Disease Center Research Resource Sharing Hub (https://www.radc.rush.edu). SEA-AD data are available through the AD Knowledge Portal (syn26223298; https://doi.org/10.7303/9618137) and the SEA-AD portal (https://brain-map.org/explore/seattle-alzheimers-disease). The open-access processed data from Ling et al. are available through the NeMO archive, collection nemo:dat-djf3v1i (https://assets.nemoarchive.org/collection/nemo:dat-djf3v1i). The aging clocks are available from Zenodo (10.5281/zenodo.15188642), and their external-validation predictions from the supplementary data of Muralidharan et al.^9^

## Code availability

All analysis scripts, the analysis plan with its dated deviations log, and the verification script are available at https://github.com/mathyslab7/Aging-Clocks and archived on Zenodo (version v1.0.0; https://doi.org/10.5281/zenodo.25309217).

## Acknowledgments

We thank the study participants and staff of the Rush Alzheimer’s Disease Center. We also thank the participants of the Adult Changes in Thought study and the University of Washington Alzheimer’s Disease Research Center, and the brain donors of the Harvard Brain Tissue Resource Center, together with their families. We thank the Seattle Alzheimer’s Disease Brain Cell Atlas consortium for making its data available, Muralidharan et al. for sharing their clock models and validation predictions, and Ling et al. for open-access processed data through NeMO.

The results published here are in whole or in part based on data obtained from the AD Knowledge Portal (https://adknowledgeportal.org/). Study data were provided by the Rush Alzheimer’s Disease Center, Rush University Medical Center, Chicago. Data collection was supported through funding by NIA grants P30AG10161 (ROS), R01AG15819 (ROSMAP; genomics and RNAseq), R01AG17917 (MAP), R01AG30146, R01AG36042 (5hC methylation, ATACseq), RC2AG036547 (H3K9Ac), R01AG36836 (RNAseq), R01AG48015 (monocyte RNAseq) RF1AG57473 (single nucleus RNAseq), U01AG32984 (genomic and whole exome sequencing), U01AG46152 (ROSMAP AMP-AD, targeted proteomics), U01AG46161(TMT proteomics), U01AG61356 (whole genome sequencing, targeted proteomics, ROSMAP AMP-AD), P30AG072975, the Illinois Department of Public Health (ROSMAP), and the Translational Genomics Research Institute (genomic). Additional phenotypic data can be requested at www.radc.rush.edu.

Study data were generated from postmortem brain tissue provided by the Religious Orders Study and Rush Memory and Aging Project (ROSMAP) cohort at Rush Alzheimer’s Disease Center, Rush University Medical Center, Chicago. This work was supported in part by the Cure Alzheimer’s Fund, NIH grants AG058002, AG062377, NS110453, NS115064, AG062335, AG074003, NS127187, MH119509, HG008155 (M.K.), RF1AG062377, RF1 AG054321, RO1 AG054012 (L.-H.T.) and the NIH training grant GM087237 (to C.A.B.). ROSMAP is supported by P30AG10161, P30AG72975, R01AG15819, R01AG17917, U01AG46152, U01AG61356.

Study data were generated from postmortem brain tissue obtained from the University of Washington BioRepository and Integrated Neuropathology (BRaIN) laboratory and Precision Neuropathology Core, which is supported by the NIH grants for the UW Alzheimer’s Disease Research Center (P50AG005136 and P30AG066509) and the Adult Changes in Thought Study (U01AG006781 and U19AG066567). This study is supported by NIA grant U19AG060909.

## Author contributions

K.T.: conceptualization, methodology, software, formal analysis, investigation, data curation, visualization, writing – original draft. H.M.: conceptualization, methodology, supervision, resources, funding acquisition, writing – review and editing.

## Supplementary material

Supplementary Note 1. Analysis plan, written before any clock was applied to SEA-AD (sections 1–9) and to the adult cohort (section 12), with addenda for additional analyses written before they were run, and the dated deviations log.

Supplementary Tables S1–S12 are provided as one Excel workbook:

S1. All SEA-AD pre-specified tests, with permutation p values and leave-one-donor-out ranges.

S2. Clock-gene matching in each cohort: genes and weight matched by identifier, and the training-donor checks.

S3. Sensitivity analyses in SEA-AD, ROSMAP results without the 12 donors with outlier libraries, and the single-cell astrocyte clock in ROSMAP.

S4. Co-pathology adjustment (Models 0, 1 and 2) by cohort, and co-pathology terms. S5. Astrocyte clock gene contributions in both cohorts.

S6. Pooled ROSMAP and SEA-AD estimates.

S7. Age tracking in all older donors, donors with pathologic AD and donors without, with age × pathologic AD interactions.

S8. Age versus pathology in the same donors: R^2^ contributions and tests. S9. Co-pathology exclusion by cohort and pooled.

S10. Expected-correlation calculation: inputs and sensitivity to the assumed validation age spread.

S11. Adult cohort: full-range results, age windows with quarter counts and batch composition, two-segment model, schizophrenia and combined analyses, sensitivity analyses.

S12. Adult cohort and late-life cohorts: gene contributions to the age slope and the Braak-stage association for all four clocks, with and without clock weights.

## Supplementary figures

**Supplementary Figure S1.**
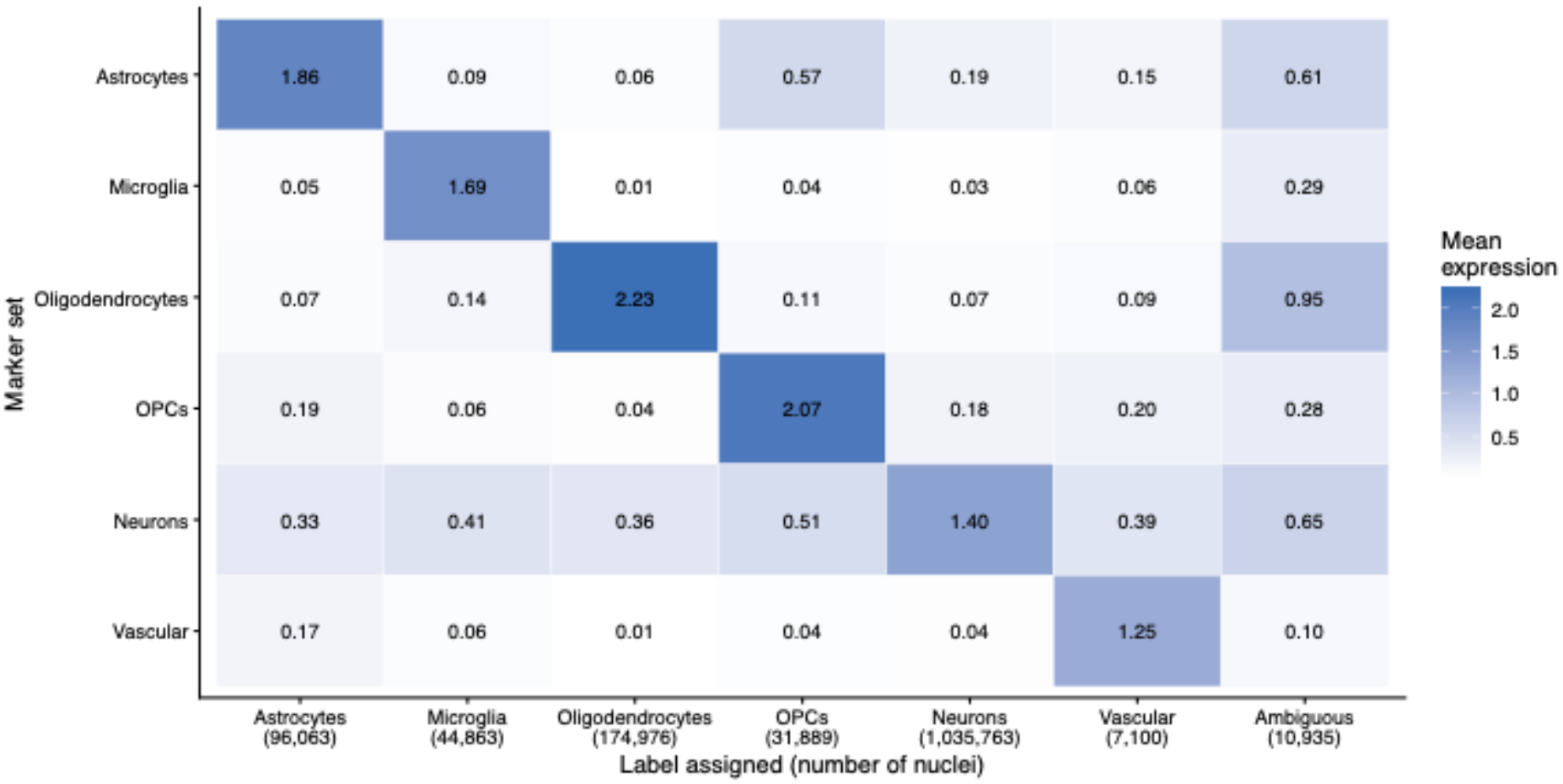
SEA-AD cell-type labels. Mean normalized expression of each marker set (rows) among nuclei assigned each label (columns; number of nuclei in parentheses), across all 183 libraries. Each glial and vascular marker set is highest in its own label (1.25–2.23, versus at most 0.57 in any other assigned cell type; nuclei labelled ambiguous show mixed signal and were excluded); lower neuronal-marker expression in glial labels (0.33–0.51) is consistent with ambient neuronal RNA.

**Supplementary Figure S2.**
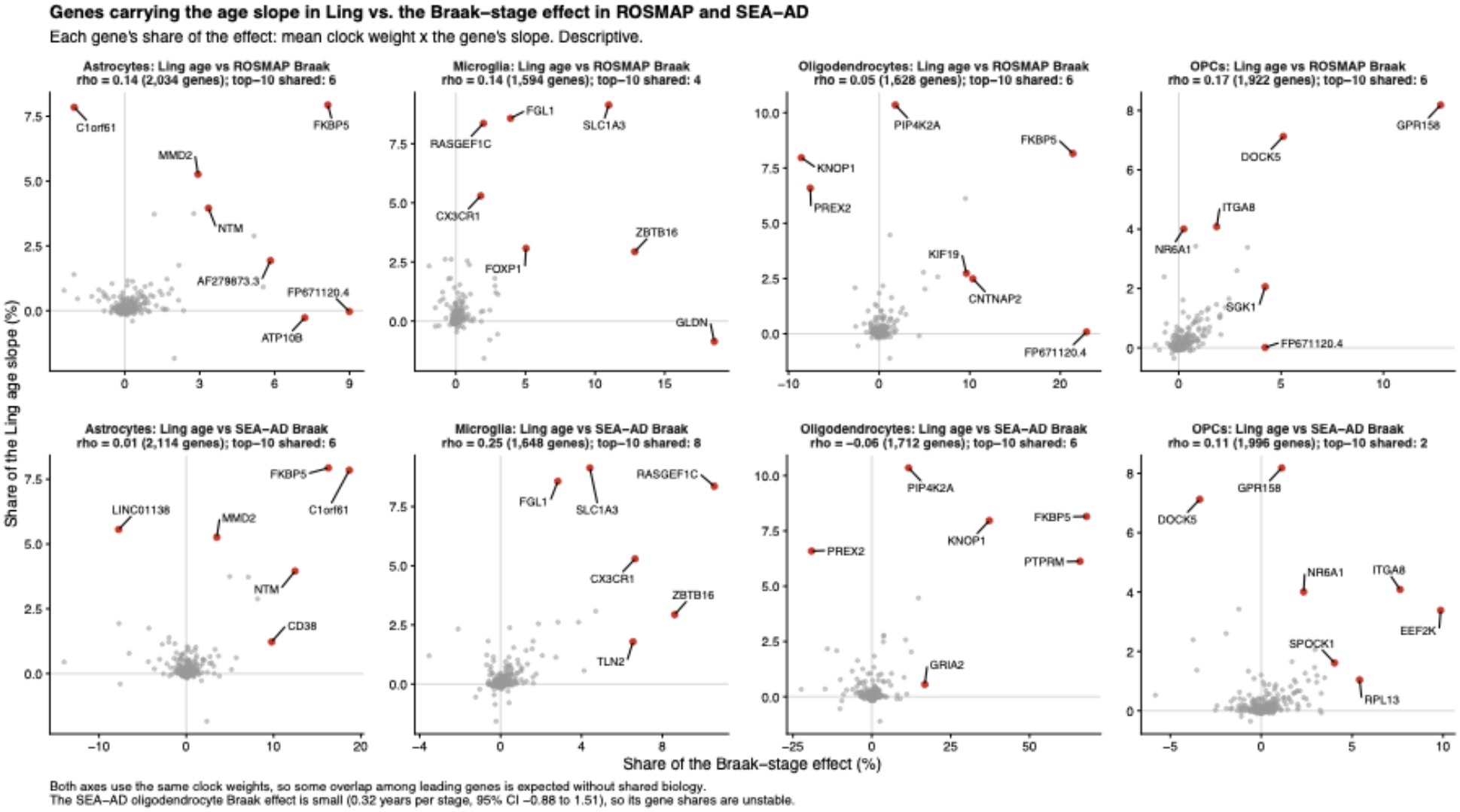
Genes contributing to the age slope across adulthood and to the Braak-stage association. Each point is a clock gene: its share of the clock’s age slope among Ling donors without schizophrenia (y) against its share of the Braak-stage association in ROSMAP (top) or SEA-AD (bottom) (x); shares are the mean clock weight × the gene’s slope, as a percentage of the net coefficient. Labelled genes are the four largest on each axis. Panel titles give the Spearman correlation across genes and the number of genes shared among the ten leading contributors. Both axes use the same clock weights, so some overlap among leading genes is expected without shared biology; the SEA-AD oligodendrocyte Braak-stage association is small (0.32 years per stage, 95% CI −0.88 to 1.51), so its gene shares are unstable. Descriptive.

